# Self-supervised Bayesian denoising using Poisson and Poisson-Gaussian noise models

**DOI:** 10.64898/2026.12.18.775105

**Authors:** Tijmen H. de Wolf, Julie Nonnekens, Ihor Smal

**Affiliations:** Department of Molecular Genetics, Erasmus University Medical Center, Rotterdam, the Netherlands; Department of Radiology & Nuclear Medicine, Erasmus University Medical Center, Rotterdam, the Netherlands; Department of Biology, Utrecht University, Utrecht, the Netherlands

**Keywords:** Poisson noise, Poisson-Gaussian noise, Bayesian denoising, self-supervised, fluorescence microscopy

## Abstract

**Background:** Fluorescence microscopy plays a crucial role in the life sciences, however low photon counts often result in noisy images that are corrupted with Poisson noise or a mixture of Poisson and Gaussian noise, the dominant noise sources in fluorescence microscopy.

**Results:** We describe a novel self-supervised method for denoising images corrupted by Poisson noise or a mixture of Poisson and Gaussian noise. The training of the underlying neural network was performed using the concept of a blind-spot model, facilitating the self-supervised training, which we extended using a new loss function without any approximations for the Poisson noise component. Using Bayesian inference, our method is able to combine the network output with the actual value of the masked (by the “blind spot”) pixels and greatly improve the denoising performance. To validate the proposed approach for Poisson noise, we used the MNIST data and simulated low photon count fluorescence microscopy data mimicking typical single molecule imaging. Compared to existing approaches (which all use Gaussian approximation for the Poisson noise model), the proposed exact model improves the performance of denoising, especially for images containing small spots where the results are degraded due to the blind spot of the network, which inherently discards crucial information. For Poisson-Gaussian noise with unknown noise levels, we tested the proposed approach on publicly available fluorescence microscopy datasets and obtained the best performance on five out of the six considered datasets, scoring very similar to the supervised approaches.

**Conclusion:** Our proposed approach, which optimally deals with the mixture of Poisson and Gaussian noise without any approximations, could be of great relevance for image denoising in fluorescence microscopy. As our method makes no approximations, it is applicable to data with both low- and high-photon counts. Moreover, the same noise models arise in other fields such as astronomy or medical imaging, where our method may likewise prove beneficial.

## 1 Introduction

Fluorescence microscopy has become a vital technique in the life sciences, allowing researchers to observe previously hidden cellular structures and obtain new insight into disease mechanisms [1–3]. These structures are tagged with fluorophores, small molecules that emit light at defined wavelengths when excited by a laser [4]. The emitted light is detected by digital cameras to form images displaying the biological structures as fluorescent signals. However, the acquired images frequently suffer from low signal-to-noise ratios (SNRs). In order to limit phototoxicity for cells and have a high acquisition frame-rate, the number of collected photons is typically low, causing the images to be severely corrupted by noise [3, 5, 6].

Removal of the noise (denoising) from microscopy images is an essential step, which facilitates the correct interpretation of typically ambiguous data. Moreover, image processing pipelines often start with a denoising step, since it improves the performance of subsequent steps such as segmentation, object detection, and classification [3, 7]. In fluorescence microscopy, noise predominantly originates from two sources: Poisson distributed shot noise [3, 8, 9], due to the quantum nature of photon emission, and Gaussian distributed electronic noise from the detector system [3, 5, 6, 9, 10].

Classical noise reduction techniques include Gaussian or median smoothing, and wavelet filtering [11]. However, these methods typically have to sacrifice the preservation of fine details to obtain sufficient noise suppression. Recently, the development of Artificial Intelligence (AI) based approaches resulted in improved denoising performance compared to these classical methods. During the so-called training stage, the state-of-the-art fully supervised methods such as content-aware image restoration (CARE) [12], denoising convolutional neural networks (DnCNNs) [13] or fast and flexible denoising convolutional neural network (FFDNet) [14] learn to denoise images by optimizing the parameters of artificial neural networks (called weights) on large datasets consisting of noisy images and their corresponding high SNR (“clean”) counterparts. Typically, fully convolutional neural networks (CNNs) are applied for this purpose in combination with the mean-square-error (MSE) loss that calculates the error between the desired clean images and the CNN predictions. These AI based methods learn signal-dependent features during training to remove noise effectively while preserving edges and contrast, thereby achieving superior performance compared to classical approaches. However, high SNR image data are often not available in microscopy or cannot even be obtained (e.g. for single molecule tracking, because of the motion and bleaching of the molecules), limiting the practical applications of such supervised techniques [15–17].

To alleviate the constraint of having clean targets, Noise2Noise (N2N) [15] was developed as an alternative that does not require clean targets. N2N is trained using pairs of noisy images, containing the same underlying signal but corrupted with different realizations of random noise. The authors showed that by minimizing the MSE between the noisy target image and the network’s prediction on the noisy input image, the CNN learns to predict the expected value of the signal (which is in fact the denoised image), and in such a way results in performance similar to the supervised denoisers [15]. Similarly to supervised methods that are limited by the availability of clean data, the use of N2N is limited because the pairs of corresponding noisy images are often not available.

Therefore, recent efforts have explored unsupervised deep learning to denoise microscopy images. These unsupervised methods exclusively use noisy samples during training, and do not require access to the corresponding clean images or corresponding pairs. As the clean underlying signal is not available during training, separating true structural features from noise artifacts becomes more challenging, necessitating the use of sophisticated priors during the development of unsupervised methods. A naive unsupervised approach would train an autoencoder to reconstruct the noisy input directly. However, such a network tends to learn the identity mapping and simply reproduces the noisy image rather than removing noise, unless denoising is achieved through implicit regularisation in the network design [18] or through the optimisation dynamics of the network itself, as in the deep image prior [19]. An alternative strategy to achieve denoising while preventing the identity mapping is through the use of so-called blind-spot networks [16, 20]. Blind-spot based approaches (e.g. Noise2Self (N2S) [20] or Noise2Void (N2V) [16]) train a convolutional neural network for image denoising by predicting the value of a masked pixel (the blind spot) using only the surrounding pixels (Figure 1). Subsequent work developed blind-spot networks without explicitly masking pixel values, instead employing convolutional layers with a built-in blind spot (e.g. Noise2Kernel (N2K [21] or [22]). This allows the loss function to be computed over all pixels in the image, rather than only on the masked pixels, leading to more efficient training. Nevertheless, since the useful information about that noisy pixel (its actual value) itself is not used (because of the blind spot) the denoising performance is still suboptimal [22]. This is especially problematic for small objects occupying only a couple of pixels in the image (e.g. single molecule or astronomy imaging), where the blind spot masks most of the valuable signal.

**Fig. 1.**
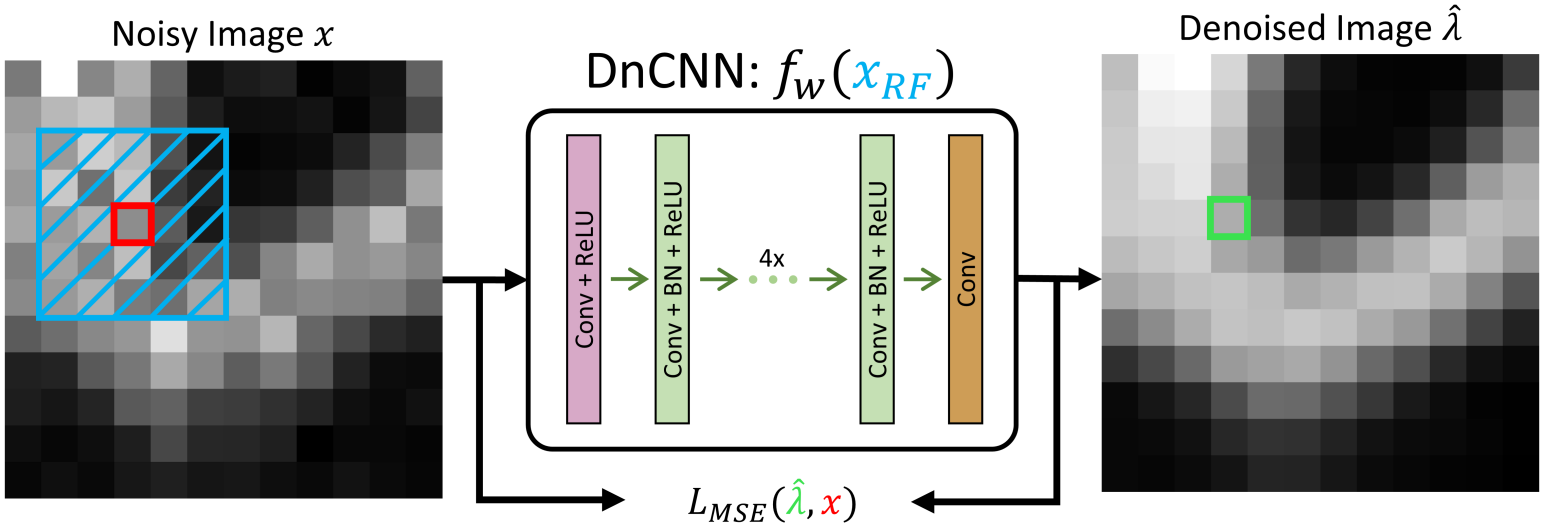
Blind-spot image denoising: the noisy input image with the masked pixel (in red) and the local neighborhood (in blue), which is used by the DnCNN network (trained using the MSE loss) to infer the value at the location of the masked pixel (in green). The size of the blue area is not fixed and increases with increasing number of the convolutional layers and increasing size of the convolution kernels.

To include the value of the masked spot during denoising using blind-spot networks, Bayesian extensions have been developed [6, 22–24]. These methods do not predict the value of the denoised pixel directly, but predict parameters of a prior probability distribution, which is later used to fuse the prior prediction with the measured pixel value using the Bayes’ rule. During the training stage, a specifically designed loss function must be introduced and used, matching exactly the noise distribution of the data (e.g. Poisson, Gaussian [22] or a mixture of both [6]). While denoising an image, the predicted parameters are used to construct the corresponding prior that balances how much information of the masked pixel value should be included in the denoised output, recovering the information otherwise lost by the blind spot. Probabilistic Noise2Void (PN2V) [16] introduces a Bayesian method without prior knowledge about the noise distribution. To include the value of the masked spot, a histogram is constructed that characterizes the distribution of noisy pixel values around their “clean” values (seen as an observation likelihood), and a CNN predicts the distribution of possible denoised pixel values (seen as a prior). Because the clean images required to construct the histogram are not available in practice, this work was further extended to be fully unsupervised ([24]), where first a “pseudo-clean” image is obtained using N2V [16].

### 1.1 Contributions

In this study, we develop a novel extension of blind-spot networks for denoising by integrating a Bayesian perspective with a correct treatment and incorporation of the Poisson and Poisson-Gaussian noise models. Previous work investigated the possibility to deal with the Poisson [22] or Poisson-Gaussian [6] noise sources but in both cases, in order to analytically derive the required loss functions, the authors relied on Gaussian approximations (with equal mean and variance) to the Poisson distribution, which are valid only when photon counts are high during imaging. Our contributions are summarized as follows:

1. We derived the exact analytical loss (required to train the blind-spot network) and inference formulation for the Poisson noise model, which is applicable to all (low/high photon count) regimes, and especially useful for low photon count cases (e.g. single molecule imaging or fast temporal acquisition).
2. We extended the formulation for pure Poisson noise case to incorporate the Poisson-Gaussian noise model without using any approximations for the Poisson distribution.
3. We adapt the Bayesian model to deal with practical and experimental limitations such as saturated (clipped) signal for 8-bit images.
4. We validated our approach through extensive experiments on both synthetic and real experimental datasets, demonstrating consistent improvements over a wide range of comparable methods reported in the literature. These improvements were most pronounced in low-photon regimes, where exact Poisson modelling matters most.

## 2 Methods

### 2.1 Bayesian approach to denoising

Instead of training a neural network to predict the values of the denoised pixels [16, 20, 21], we used a Bayesian approach (similarly to [6, 22–24]). We first illustrate the concept of Bayesian denoising using the Poisson distributed shot noise, which is considered the dominant noise source in fluorescence microscopy [3, 8, 9]. Compared to other noise sources (typically Gaussian) originating from the electronics components of the imaging system, the Poisson noise is inherent to light emission and cannot be avoided or reduced by hardware design or camera cooling [25–28]. This shot noise is inherent to the detection of light because of the discrete nature of photon emission. For Poisson noise, the SNR depends on the intensity of the signal, with brighter regions containing a higher SNR compared to dim regions. Consequently, experiments such as live-cell or single molecule imaging frequently exhibit low SNRs because the number of collected photons in these experiments is kept low to avoid phototoxicity and bleaching. The signal-dependence of Poisson noise makes it more difficult to handle analytically compared to Gaussian noise sources where the level of noise is consistent over the entire image.

Throughout this work, with a slight abuse of notation, which is frequently used in the literature and does not change the final derivations and results, we use *p*(·) to denote both probability mass and probability density functions. Frequently recurring symbols used for the derivations are depicted in Table 1. Assuming that for an image consisting of pixels on a regular grid, each measured pixel value *x* is a sample from the Poisson distribution with the expectation of *λ* events, *p*(*x*|*λ*). A non-Bayesian denoiser that utilizes a blind-spot neural network *f*_*w*_(.) (parameterized by a set of parameters {*w*}) tries to estimate the clean signal (the count rate *λ*) for that pixel using the local neighborhood *x*_RF_ of *x* (excluding *x* itself), as 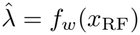 (Figure 1). Training (optimization of {*w*}) is carried out by minimizing the MSE loss between *x* and *f*_*w*_(*x*_RF_) for all pixels in the image.

**Table 1.**
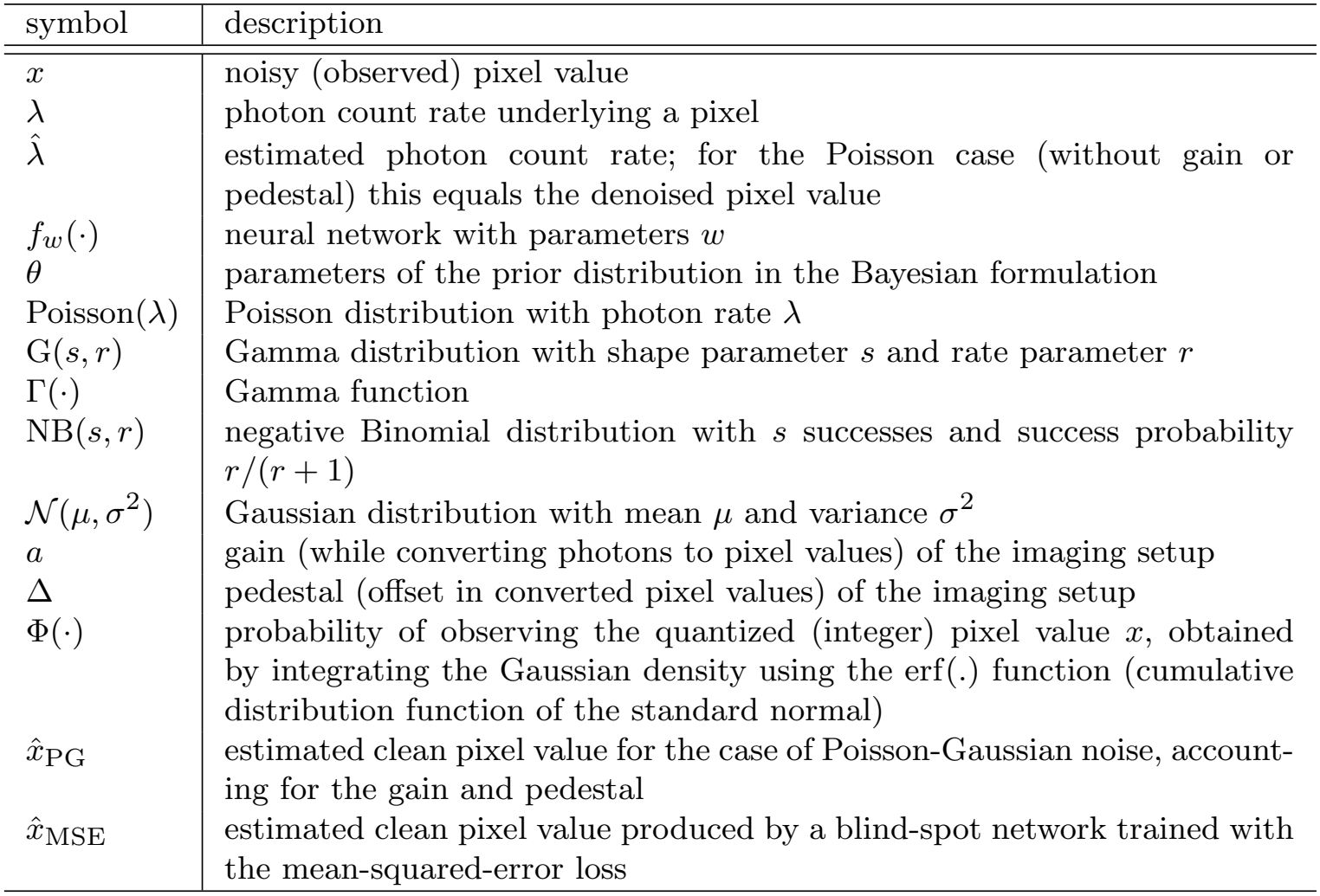
Notation table for frequently recurring symbols.

| symbol | description |
|---|---|
| *x* | noisy (observed) pixel value |
| *λ* | photon count rate underlying a pixel |
| *λ̂* | estimated photon count rate; for the Poisson case (without gain or pedestal) this equals the denoised pixel value |
| *f<sub>w</sub>*(·) | neural network with parameters *w* |
| *θ* | parameters of the prior distribution in the Bayesian formulation |
| Poisson(*λ*) | Poisson distribution with photon rate *λ* |
| G(*s*, *r*) | Gamma distribution with shape parameter *s* and rate parameter *r* |
| Γ(·) | Gamma function |
| NB(*s*, *r*) | negative Binomial distribution with *s* successes and success probability *r*/(*r* + 1) |
| 𝒩(*μ*, *σ*<sup>2</sup>) | Gaussian distribution with mean *μ* and variance *σ*<sup>2</sup> |
| *a* | gain (while converting photons to pixel values) of the imaging setup |
| Δ | pedestal (offset in converted pixel values) of the imaging setup |
| Φ(·) | probability of observing the quantized (integer) pixel value *x*, obtained by integrating the Gaussian density using the erf(.) function (cumulative distribution function of the standard normal) |
| *x̂*<sub>PG</sub> | estimated clean pixel value for the case of Poisson-Gaussian noise, account-ing for the gain and pedestal |
| *x̂*<sub>MSE</sub> | estimated clean pixel value produced by a blind-spot network trained with the mean-squared-error loss |

Within the Bayesian setup, the parameter *λ* is considered to be a random variable that requires a prior distribution *p*(*λ*|*θ*), parameterized by *θ* ∈ ℝ^*n*^, which also reflects the underlying biological processes better, where the labeling with fluorescent proteins is stochastic in nature and should not be described by a deterministic parameter *λ*. Here, the network learns how to produce the parameter estimates *θ* = *f*_*w*_(*x*_RF_) that optimally parametrize *p*(*λ*| *θ*) for each pixel based only on the local neighborhood *x*_RF_ (Figure 2). In the statistical literature, methods that estimate the prior distribution from the data itself and subsequently incorporate this estimate into a Bayesian framework are collectively referred to as Empirical Bayes methods. The training in this case requires the definition of a so-called likelihood-based loss function using *p*(*x*| *θ*) (e.g. the minimization of −log *p*(*x* |*θ*)), which in this case can be written as a combination of the known Poisson noise model and the prior as

**Fig. 2.**
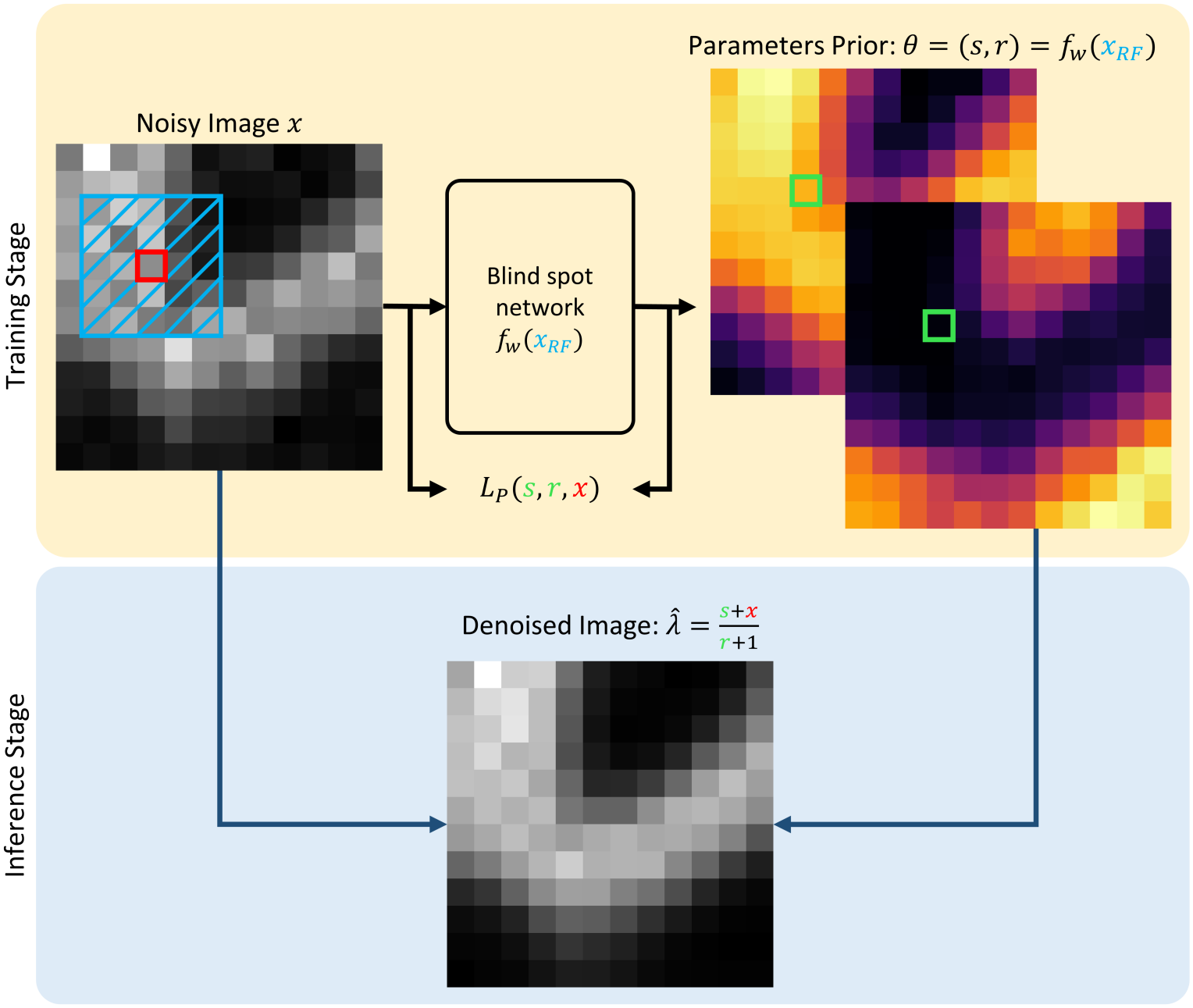
Bayesian image denoising using a blind-spot network for Poisson noise. During the training stage, the output for the masked pixel (in red) is predicted using the local neighborhood (in blue) using a blind-spot network. The predicted output is a spatial map containing the parameters *s* and *r* of the Gamma distribution, which is in this case is conjugate to the Poisson noise model. During the training stage, the loss is calculated by optimizing a loss function specifically designed for Poisson noise. During the inference stage, the predicted values of *s* and *r* are combined with the masked pixel to incorporate the noisy measurement in the denoised result.

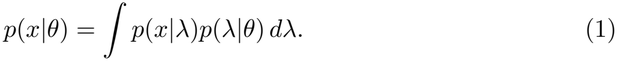

For the analytical tractability of the loss required for the training of the neural network, it should be possible to marginalize the integral in eq. (1), meaning that the prior should be chosen as a conjugate to the likelihood.

During the inference, when the trained model is used to denoise an image, we can include the actual pixel value (Figure 2) that was masked by the blind spot using the Bayes’ rule to obtain *p*(*λ*| *x, θ*) ∝ *p*(*x*| *λ*)*p*(*λ*|*θ*), from which we can compute the optimal estimate (the denoised pixel value) as the expectation of the posterior 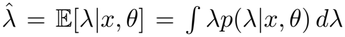. The main requirement for this approach to work is that *p*(*x*|*θ*) and *p*(*λ*|*x, θ*) are analytically tractable.

#### 2.1.1 Gaussian approximation to the Poisson noise model

To make the described Bayesian framework tractable, the previous literature [6, 22] focused on approximating the Poisson distribution with a Gaussian of equal mean *µ* and variance *σ*^2^ (both equal to *λ*), to derive the required loss for the training. This Gaussian approximation is valid only for high photon counts, where the Poisson distribution is well approximated by a Gaussian. Since fluorescence microscopy frequently operates in the low-photon-count regime, this assumption is often violated. Here, *θ* = (*µ, σ*), and the conjugate prior to the Gaussian likelihood is also Gaussian, resulting in

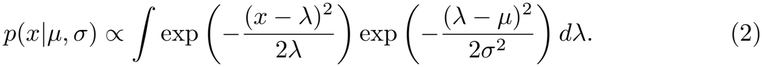

As this integral is intractable, typically a second approximation (*λ* in the denominator is replaced with *µ*) is used [6, 22], which potentially reduces the accuracy of the denoising even further. In such a case, the convolution of two Gaussians leads to another Gaussian with the mean *µ* and variance *σ*^2^ + *µ*. Hence, the required negative log-likelihood for training is given by

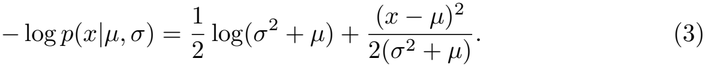

During the inference, the posterior *p*(*λ*|*x, µ, σ*) has a Gaussian form and the optimal estimate 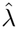 for each pixel is readily obtainable as

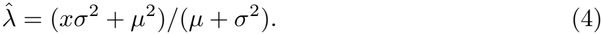

In Section 4, while reporting the results on using eqs. (3) and (4) for the training and inference, respectively, we refer to this model as “Gaus”.

#### 2.1.2 Approximation using Anscombe transform

Another way to handle Poisson noise within an analytically tractable (Gaussian) framework is to use so-called variance stabilizing transforms [29]. The Anscombe transform, for example, is frequently used to transform the distribution of noisy pixels into a zero mean unit-variance Gaussian as 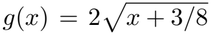 (with an existing inverse transform) [30]. The likelihood in this case simplifies as *p*(*x*|*λ*) ∝ exp (−0.5(*x* − *λ*)^2^) (which also avoids the mentioned approximation in the denominator that *µ* = *λ*), resulting in the following loss for the training

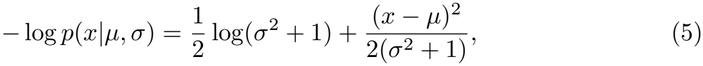

and the corresponding estimate 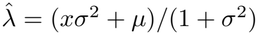. In Section 4 we will refer to this method as “Ansc”.

#### 2.1.3 Bayesian denoising using exact Poisson noise model

Here, we present an analytically tractable derivation of the required *p*(*x*|*θ*) and *p*(*λ*|*x, θ*) in the case of Poisson noise model, without any approximation. To accommodate the Poisson distribution in eq. (1), which states that the measured pixels are sampled from *p*(*x*|*λ*), we use a Gamma distribution G(*λ*|*s, r*) = *r*^*s*^*λ*^*s−*1^ exp(−*rλ*)/Γ(*s*) (parametrized with the shape *s >* 0 and rate *r >* 0, with expectation E[*λ*] = *s/r*) as a conjugate prior, assuming *λ* ~ G(*s, r*). In this case, the blind-spot network is trained to predict (for each image pixel) *θ* = (*s, r*) (see also Figure 2). Thus, eq. (1) can be written as

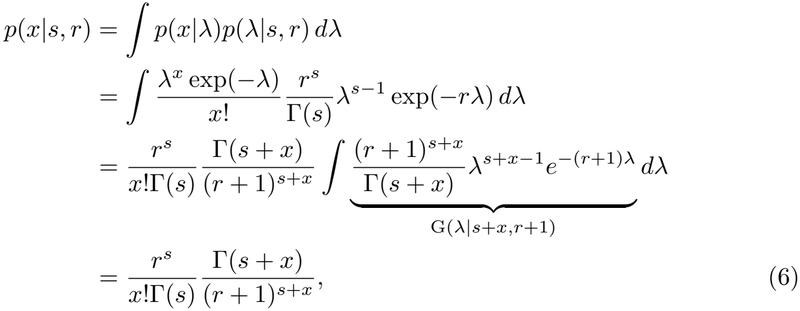

The resulting expression is the Negative Binomial distribution NB(*x*|*s, r*), with *s* successes and success probability *r*/(*r* + 1). The corresponding negative log-likelihood, required for training the blind-spot network (*s, r*) = *f*_*w*_(*x*_RF_), is given by

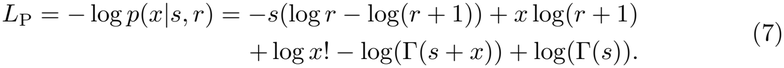

For the practical computation of the logarithm of the Γ function, we used the existing PyTorch implementation (`lgamma` function). As a result, the loss can be computed efficiently, accounting for only 2.7% of the total training time. This computation cost is comparable to that of the Gaussian approximation from eq. (3), for which loss computation constitutes 2.2% of the total training time.

During the inference, to obtain the optimal estimates of 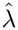 within the Bayesian formalism, we require *p*(*λ*|*x, s, r*) ∝ *p*(*x*|*λ*)*p*(*λ*|*s, r*), given the output of our network (*s, r*) and the input image pixels *x*, which is also analytically tractable and results in

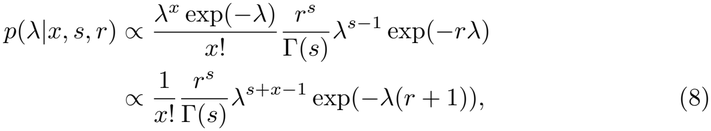

which, upon normalization, yields

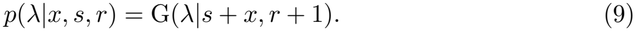

As a result, the posterior mean is just the mean of G(*s* + *x, r* + 1), and the denoised image pixels are estimated as (see also Figure 3)

**Fig. 3.**
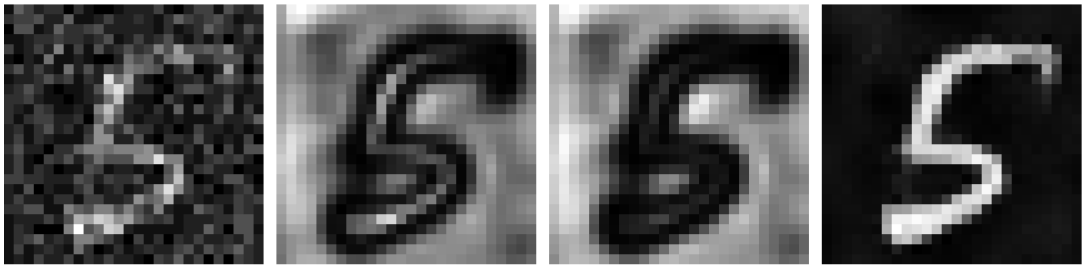
From left to right: an example of a noisy input image, the estimated shape *s* and rate *r* values for each pixel location and the inferred denoised result 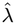.

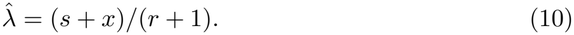

This estimate can be rewritten as a linear combination of the prior mean (*s/r*) and the measurement *x* as 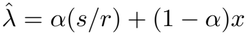, where *α* = *r*/(*r* + 1). Intuitively, when *r* is small, reflecting high uncertainty in the prior, 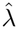 is primarily determined by *x*. In contrast, the inference for large values of *r* places greater weight on values of *s* given by the blind-spot network, effectively ignoring the noisy observation *x*. In Section 4, we refer to this method (using the exact Poisson noise model) as “Pois”. Imaging systems often incorporate a gain factor *a* that scales the measured photon counts *k* into pixel intensities as *x* = *ak*, where *k* ~ Poisson(*λ*). For the case of Poisson noise this scaling can always be reverted by observing the image histogram (which will have regular discontinuities (“gaps”) within the range of intensity values) and calculating the gain factor, or taking it as known (user-defined) from the actual microscopy experiment. Therefore, our exact model for Poisson noise does not incorporate the gain.

### 2.2 Bayesian denoising using exact Poisson-Gaussian noise model

In majority of practical applications, images are corrupted by a combination of multiplicative Poisson and additive Gaussian noise. The Poisson noise arises due to the quantized nature of light, whereas the Gaussian noise arises from multiple sources when converting the detected photons to a digital signals [31–33]. The sources include amplification, thermal noise, quantization noise, the contribution of which is often modelled by a single Gaussian [31, 32]. Although Gaussian noise sources can be limited through hardware design or camera cooling [25–28], for most imaging systems this is either infeasible or not done in practice. Here, we consider the following general Poisson-Gaussian image formation process [34]:

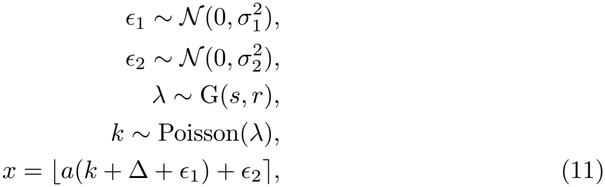

where ⌊.⌉ indicates the quantization, the rounding operation to the nearest integer by the analog to digital converter, 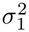 and 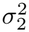 are the variances of the Gaussian noise components (corresponding, for example, to the dark shot noise and the read noise of cameras) and Δ is the pedestal. The imaging sensors always add some base “pedestal” current level to the collected and converted photo-electrons before forming the pixel values, which constitutes an offset-from-zero of the output data [34].

To simplify the system, we can combine the two Gaussian components and model them as a single additive component *ϵ* ~ *N* (*µ*_*ϵ*_, *σ*^2^), where 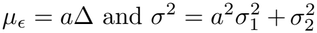, resulting in the image formation process *x* = ⌊*ak* + *ϵ*⌉. The model with a single Gaussian term is similar to those used in [5, 6, 10, 31, 32, 34, 35]. For the considered Poisson-Gaussian case the image histograms do not contain discontinuities (missing intensity levels), so the gain *a* cannot be easily calculated from the data and needs to be estimated during training.

#### 2.2.1 Exact Bayesian loss using the Poisson-Gaussian noise model

Here, we extend the previously derived likelihood *L*_P_ to incorporate the mixture of Poisson-Gaussian noise. The probability of observing a noisy measurement *x, p*(*x*| *k, σ, a*, Δ), is a function of the Poisson count *k* and an additive Gaussian noise component with static (without prior distributions) parameters. A full Bayesian treatment of those parameters with corresponding priors forbids any further analytical derivations of the loss, which can be useful for the training. The standard deviation of the Gaussian component *σ* is treated as a global parameter (as well as *a* and Δ) that is the same for all pixels, as it depends on the imaging hardware and not the imaged sample, similarly to [6, 22]. The resulting likelihood from eq. (1) can now be extended as

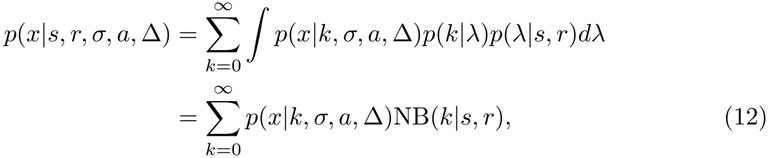

where the second step uses the result from eq. (6), and *p*(*x*| *k, σ, a*, Δ) is the probability of observing a pixel value *x* given a normal distribution with mean *a*(*k* +Δ) and standard deviation *σ*. As the pixel values are rounded to integers due to the quantization, the probability of observing *x* is to be calculated on the interval 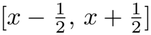 as

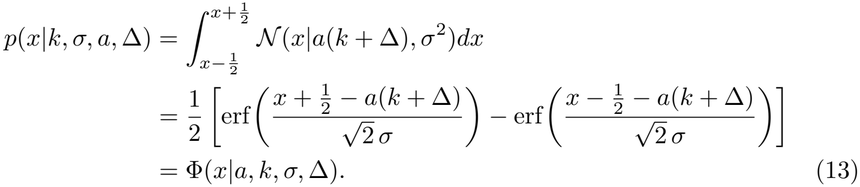

The resulting final likelihood for training with a Poisson-Gaussian noise model is now obtained by combining (12) and (13):

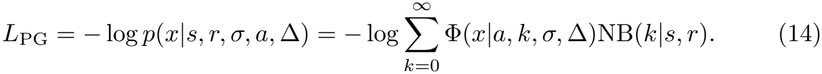

Because the resulting expression contains a summation, the loss is computationally more expensive compared to the pure Poisson case. However, efficient implementation of this computation in PyTorch using the idea of “broadcasting” limits the loss computation to approximately 9% of the total training time. For inference we now obtain

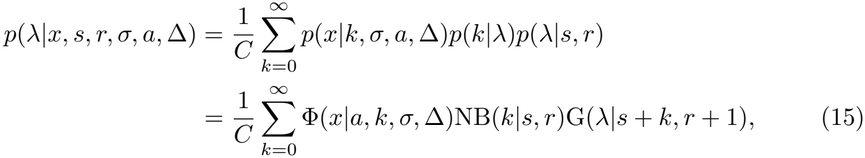

where we used the same derivation steps as in eq. (6) to simplify the result. The normalizing constant in this case *C* = ∑_*k*_ Φ(*x*|*a, k, σ*, Δ)NB(*k*|*s, r*).

To compute the desired estimate 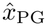 for the Poisson-Gaussian case, we need to find the estimate of the count rate 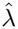 using the posterior (15) as:

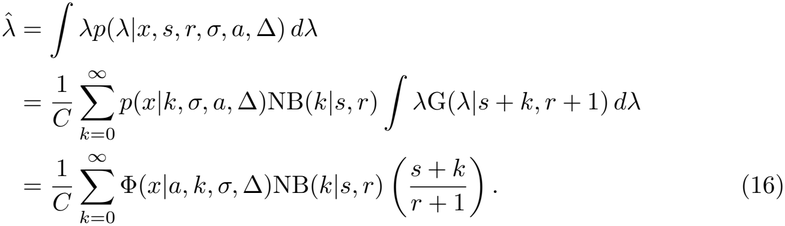

Similarly to (10), this result can be seen as a weighted combination of the prior and posterior means, 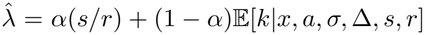. Then, the image intensities in the denoised image are given as 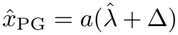. Despite the required summation, inference remains efficient, requiring only 4.2 seconds to process 100 images of size 512×512 pixel on a single NVIDIA RTX 3090 GPU using *k* in the range [0, 150].

#### 2.2.2 Gain and pedestal estimation

Imaging setups used in fluorescence microscopy (e.g. confocal or brightfield microscopes) offer control over gain and pedestal during acquisition of the image data. Although our Bayesian loss incorporates both parameters, optimizing the gain and pedestal simultaneously with estimation of the parameters *s* and *r* during the training did not result in stable and accurate estimation. Therefore, these were not treated as learnable parameters. To estimate their values, we trained the DnCNN network [13] using the MSE loss from N2S [20] to estimate a pseudo-clean image 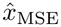, which further served as an estimate of the theoretical expectation E[*x*] = *a*(*λ*+Δ). The resulting pseudo-clean images were used to construct a 2D histogram, with the horizontal-axis corresponding to the binned 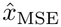 values and the vertical axis corresponding to the observed noisy measurements *x* (Figure 4). Based on the Poisson-Gaussian model (eq. 11), it is straightforward to show that the second central moment (variance) *µ*_2_ = E[(*x* − E[*x*])^2^] is *a*^2^*λ* + *σ*^2^. As our observations are rounded to the nearest integer, the Sheppard’s correction method [36] can be used to correct the estimate for the variance by a value 1/12. However, as for our data the variance is large compared to the rounding interval, such correction is negligible. The third central moment *µ*_3_ = E[(*x* − E[*x*])^3^] is given by *a*^3^*λ*, and is unaffected by the rounding [37]. Using the measured second and third central moments for each binned value of 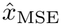, and taking into account the assumption that 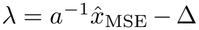, the gain, pedestal and sigma can be estimated by solving the following system (linear in terms of 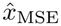)

**Fig. 4.**
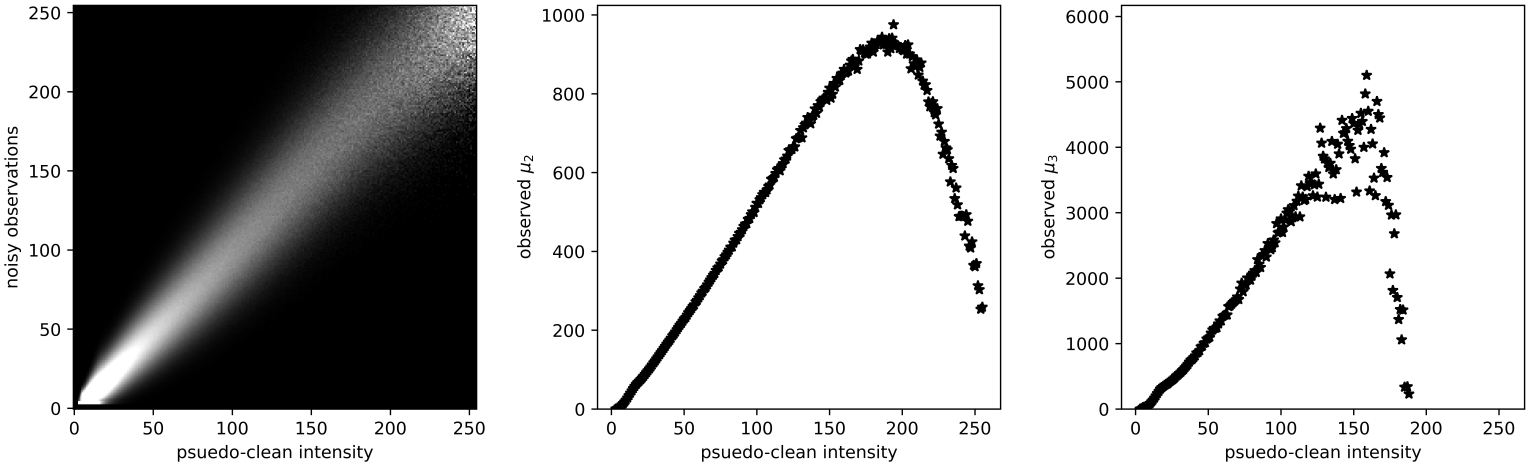
Estimation of the gain and pedestal for Poisson-Gaussian corrupted data. The left panel shows a 2D histogram constructed by binning the pseudo-clean pixel values and the corresponding observed noisy measurement (for each pixel location in the image). The middle panel shows the observed variance of the noisy measurements as function of the pseudo-clean values. The right panel shows the observed *µ*_3_ of the noisy measurements as function of the pseudo-clean values.

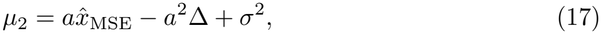

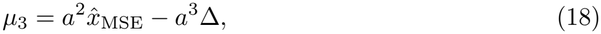

In practice, we found *µ*_3_ to be too noisy, producing unreliable estimate of Δ and lowering the accuracy of estimating *a*. We therefore, implemented a more reliable method by performing a weighted linear fit on *µ*_2_, where the weights for each bin are set to the number of observations in the corresponding bin. The slope of this fit corresponds to *a* and the offset equals −*a*^2^Δ + *σ*^2^, from which we calculated Δ by neglecting the effect of *σ*. An alternative approach would be to take the minimal value found in the pseudo-clean images to estimate the pedestal and use *µ*_2_ to solve for both the gain *a* and *σ*. However, this way of estimating relies on the presence of “empty” (background) regions in the image (without the signal), which is not always the case. At the same time, for majority of modern imaging setups, the above estimation is not needed as the required information about the gain and pedestal is either stored in the metadata during the acquisition or can be obtained using straightforward independent calibration procedures.

#### 2.2.3 Loss function for clipped data

Typical experimental data is still frequently recorded or stored using an 8-bit representation, which results in pixel values “clipped” at the intensity level of 255. Such clipping censors the actual high values, resulting in underestimation of true variance (see the falling slope in *µ*_2_ in Figure 4). In literature, such clipping is not incorporated in the above-mentioned models and could result in reduced performance. To validate that, we also constructed a variant of the loss function that deals with the clipping by calculating the cumulative distribution for the likelihood:

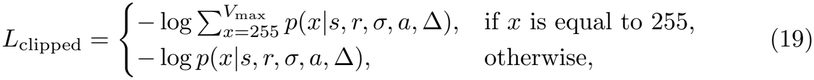

where *p*(*x*|*s, r, σ, a*, Δ) is calculated as in eq. (14) and the cumulative distribution is evaluated until some (hypothetically the highest) pixel value *V*_max_ which was clipped to 255 (in our experiments we set *V*_max_ to 300).

#### 2.2.4 Regularization term

For the Poisson-Gaussian denoising we included another addition to stabilize the training and improve the convergence speed. We extended the output of our neural network architecture, which initially produced 2 channels that predicted *s* and *r* (the parameters of the Gamma distribution) (Figure 2) with a third channel that predicts 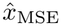 trained with the same MSE loss that was used to train N2S and N2V [16, 20]. The output of the third channel is a good approximation to the clean/denoised image as methods like N2S and N2V already provide good denoising performance. The output 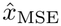 is used to regularize the mean intensity predicted by *s* and *r* layers as follows:

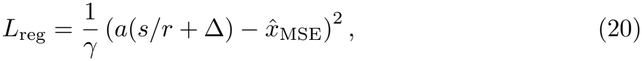

where *γ* is the weighting factor which is set to the maximum possible value in the dataset (255 for 8-bit and 65535 for 16-bit images). While calculating *L*_reg_ the gradients for the network weights are only calculated for *s* and *r* outputs, enforcing the mean of the Gamma distribution (*s/r*) to converge to approximately the same mean as 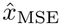 without changing the prediction of 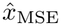.

## 3 Experimental setup

Our proposed methods (trained with the exact Poisson and Poisson-Gaussian model) were trained using the DnCNN architecture (Figure 1) used in N2S [20] using the Adam optimizer with a learning rate of 0.001. For the Poisson corrupted data, 6 layers and 16 channels were used to prevent overfitting. To denoise the Poisson-Gaussian corrupted data, we removed the `batchnorm` layers, added additional `softplus` activation, and increased the number of layers and channels to 8 and 64 respectively. The initial learning rate was set to 0.0001, while the initial learning rate for *σ* was set to 0.05. The learning rate was halved every 20 epochs. Training was performed using a batch size of 32 unless otherwise specified. In addition to the N2S masking strategy, we also evaluated several alternative methods based on the idea of blind-spot training. We modified the architecture from N2K [21], which employs convolutional layers with a built-in blind spot, by removing the skip connections, as these were not effective during our experiments. Furthermore, we removed the normalization layer and used 64 channels across all 8 layers of the network.

Denoising quality was quantified using the metrics most frequently used in the field: the Peak Signal-to-Noise Ratio (PSNR) defined as 10 log_10_ 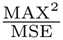 where MAX is the maximum value in the dataset and MSE is calculated between the predicted results and the ground-truth image. We also calculated the Structural Similarity Index Measure (SSIM) as defined in [20].

To calculate the Poisson-Gaussian loss (eq. (14)), we truncated the range of summation for *k*. The exact likelihood requires an infinite number of terms, but in practice both terms under the sum become vanishingly small for values of *k* that are way larger than the true photon count. Therefore, in our experiments, we used *k* ∈ [0, 150] as for all of the considered datasets this was enough to include, taking into account the actual number of photons. In practice, a suitable upper value for *k* is easily obtained by approximating the maximum photon count as the maximum image intensity divided by the estimated gain, and setting the limit above this value so that the remaining terms in the sum become vanishingly small.

### 3.1 Poisson corrupted data

The proposed approach was quantitatively evaluated using two simulated datasets that contained Poisson noise. The first one is a modification of the MNIST data [38], where a non-uniform background (slowly varying spatially in intensity (in the range of 0-5)) was added to the actual signal (the digit intensities, rescaled to be in the range of 0-6) before corrupting with the Poisson noise, mimicking the low photon count regime, where the Gaussian approximation might break.

The second dataset contained synthetic images of diffraction-limited spots to simulate single molecule imaging experiments. The images were generated following a standard setup for simulating single-molecule data [39, 40], by placing the Gaussian-like point-spread function of a microscope on a high-resolution grid, and integrating the signal for each pixel to construct the output image containing the ground-truth count rate. These count rates were used to construct the noisy images by corruption with the Poisson noise. The clean images were used for computation of the performance metrics and for training of the fully supervised methods. We simulated 3 cases with varying noise levels: low, med and high with a signal strength of 16, 12, 8 respectively, on top of a non-uniform background with a maximum value of 6. 500 images of 32×32 pixels were used for training and 100 for testing. For the MNIST data, 25 epochs were sufficient for training, while for the single molecule data the training used 250 epochs. The performance of the proposed Bayesian method, which employs an exact Poisson model, was compared against Bayesian methods using the Gaussian approximation or Anscombe transform, a non-Bayesian network trained with an MSE blind-spot loss, and a supervised network. For these experiments, all networks used the same DnCNN architecture.

### 3.2 Poisson-Gaussian corrupted data

To evaluate the quality of denoising using the proposed loss *L*_PG_ which optimally handles the Poisson-Gaussian noise, six publicly available datasets of real experimental fluorescence microscopy data were used. Zhang et al. [5] published 12 fluorescence microscopy datasets imaged with confocal, two-photon or widefield microscopes. Similar to [6, 23], we used the Confocal Mice, Confocal Fish and Two-Photon Mice dataset to test our method. Training was performed for 50 epochs. The data contained 8-bit images obtained using confocal or two-photon microscopes. Each dataset contained 20 Fields-of-View (FOVs), each containing 50 noisy acquisitions. The ground-truth images are obtained by averaging those 50 acquisitions. The 19th FOV was withheld for testing, similar to [5, 6, 23].

Furthermore, we used three other publicly available datasets from Prakash et al. [24] for benchmarking. They contained 16-bit images obtained using a confocal pinhole (mouse skull nuclei dataset) or spinning disk microscope (convallaria and mouse actin dataset). Each dataset contained a single FOV with 100 noisy realizations (convallaria and mouse actin) or 200 noisy realizations (mouse skull nuclei). The ground-truth images were also obtained by averaging the noisy realizations. As only a single FOV is available, testing is performed on crops obtained from the same images that were used for training, as it was done by [6, 24]. Training was carried out for 100 epochs, except for the mouse skull nuclei. For the latter case, the training ran for 200 epochs, where for the first 60 the additional regularization *L*_reg_ was not used, as the convergence was slow and the initial starting point was found to be unstable.

The performance of our approach was also compared to 4 unsupervised denoising methods: N2V [16], Bootstrap GMM and Bootstrap Histogram [24] and the Bayesian Poisson-Gaussian model, which uses Gaussian approximation for the true Poisson component [6] (which we will refer to as “Gaus. Gaus.”). To quantitatively compare the mentioned self-supervised methods to fully supervised approaches, a supervised U-Net [12, 41], N2N [15] and PN2V [23] were included. All competing methods were evaluated using the original implementations provided by their respective authors, retaining the original network architectures and, unless specified otherwise, the original hyperparameters. Exception to this are the supervised U-Net and N2N where we used the implementation of the authors of the Bootstrap GMM and Bootstrap Histogram [24].

## 4 Results

### 4.1 Denoising the Poisson corrupted data using *L*_P_ loss

All described Bayesian losses were implemented and evaluated using the N2S as our blind-spot (backbone) network. In principle, other blind-spot architectures (e.g. N2V [16], or [17, 21, 22, 42]) can be used as a replacement, but for the Poisson denoising we focused solely on measuring the performance gains due to the proper modeling of the image formation process, trying to eliminate the influence of other factors, such as tweaking of the network architecture.

#### 4.1.1 Denoising the MNIST data

We used the MNIST images to benchmark the proposed Bayesian denoising for Poisson distributed data and relate to previously published benchmarks and literature, which frequently use this dataset. Examples of the different denoising methods are shown in Figure 5. The proposed model (Pois.) achieved an SSIM of 0.83, outperforming all other models (Table 2). N2S with the MSE loss obtained the best performance in terms of PSNR, scoring 53.6 followed (with negligible difference) by the Pois. with PSNR of 53.4.

**Fig. 5.**
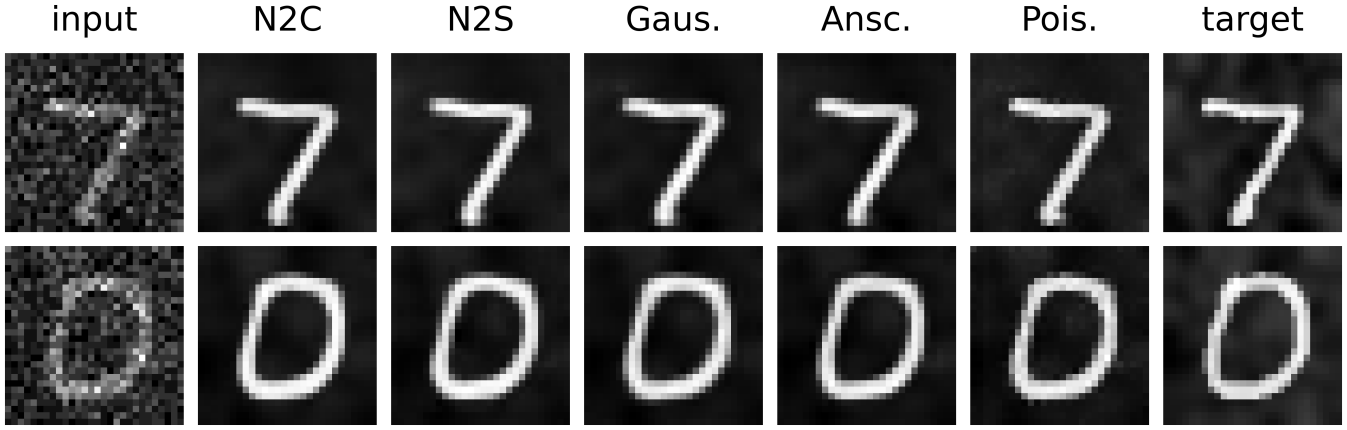
Examples of the denoising results using the considered methods and the MNIST dataset corrupted with Poisson noise.

**Table 2.** PSNR and SSIM measures for the MNIST data (best results for the unsupervised methods are in bold, except the supervised N2C).

| method | noisy input | N2C | MSE | Gaus. | Ansc. | Pois. |
|---|---|---|---|---|---|---|
| PSNR | 42.97 | 53.90 | **53.61** | 53.32 | 52.83 | 53.40 |
| SSIM | 0.45 | 0.83 | 0.82 | 0.82 | 0.82 | **0.83** |

The parameters *s* and *r* of the Gamma distribution show a specific spatial pattern (see Figure 3). Regions without edges (the background or the middle of the digit) have high values for *s*. This indicates the actual noisy measurement is not contributing much to the denoised output in these regions. However, near the edges of the digits the value of *s* is much smaller, indicating the noisy measurement is combined with the prediction made by the blind-spot network. This observation indicates that our Bayesian approach effectively balances the contribution of the noisy measurement. It did not experience a mode collapse where *s* would become uniformly large over the entire image, causing the noisy measurements to mostly be ignored.

#### 4.1.2 Denoising the single molecule imaging data

To further test the applicability of the proposed approach to biological/microscopy images, we used the realistically simulated single-molecule data. Due to the small size of these diffraction-limited objects (about 2×2 or 3×3 pixels), any blind-spot architecture occludes most of the object of interest during training, while trying to infer the object appearance just using the information from the non-occluded neighborhood, which inherently leads to suboptimal performance. We simulated 3 different cases with varying amounts of noise (Figure 6). Training N2S with an MSE loss, resulted in the PSNR of 41.8 and SSIM of 0.43 for the “high” noise level (Table 3). The Gaus. resulted in decreased performance both in terms of PSNR and SSIM. Ansc. showed increased PSNR over N2S except. The proposed model with a Poisson noise model outperformed all other unsupervised methods and approached the result of fully supervised N2C, trained using the actual ground-truth.

**Fig. 6.**
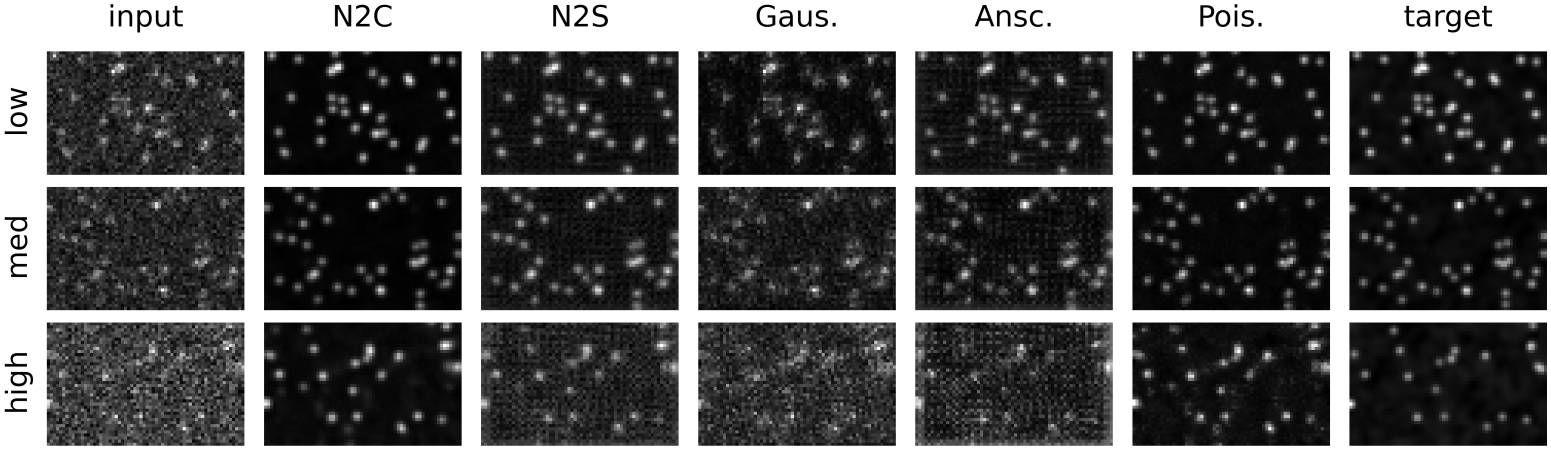
Examples of the denoising results using the spots data (columns represent different methods, rows different noise levels).

**Table 3.**
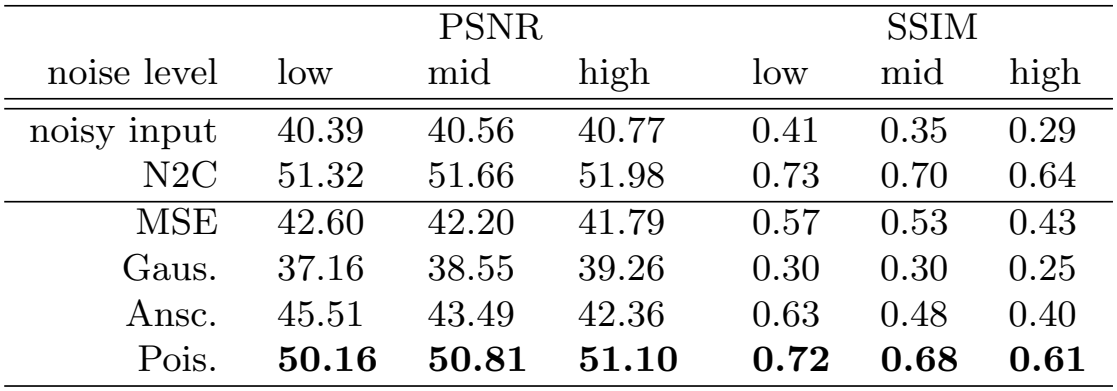
PSNR and SSIM for the single molecule data (best results are in bold, except N2C).

### 4.2 Denoising the Poisson-Gaussian data using *L*_PG_ loss

#### 4.2.1 Ablation study of clipped loss

The Confocal Mice, Confocal Fish and Two-Photon Mice data are 8-bit images which therefore contain clipped pixels. The presented Bayesian model with the Poisson-Gaussian loss function (eq. (14)) miscalculates the probability of observing clipped pixel values. To test if the loss function is sensitive to the presence of clipping we used the Two-Photon Mice data and trained using the loss function without clip correction (eq. (14)) and a loss function that incorporates clipping (eq. (19)). As the computation of the loss function with clipping is memory expensive, the batch size was reduced to 8 for these experiments and we set *V*_max_ = 300. In the raw data, as obtained from Zhang *et al*. [5], 0.15% of the pixels are clipped. The loss function that corrects for this clipping did not improve performance in terms of PSNR (Table 4). To test a case with more severely clipped images, we clipped the dataset at a pixel value of 125 which resulted in 1.15% of pixels being clipped. In order to calculate the clipped loss, the lower limit of the sum in eq. (19) was set to 125 as well. The loss function that included clipping in the model improved the performance, achieving a PSNR of 33.42 compared to 31.12 for the model without clipping. As the difference was negligibly small for the raw data, in further experiments with 8-bit data we did not include the clipped model, as calculating the cumulative distribution is memory intensive.

**Table 4.** PSNR to test the inclusion of clipping in the Bayesian model.

|  | Percentage clipped |  |
| loss function | 0.15% | 1.15% |
|---|---|---|
| without clipping | 34.05 | 31.12 |
| with clipping | 34.06 | 33.42 |

#### 4.2.2 Sensitivity analysis for gain & pedestal

For the real experimental image data, the exact values of the gain and pedestal might often be not known or not recorded/stored. As a solution, we trained a blind-spot network to estimate these parameters. However, this estimation procedure is not guaranteed to find the correct values, but only the estimates. To determine the sensitivity to these parameters, we used to Two-Photon Mice data and determined the gain and pedestal using the available ground-truth data. This resulted in a gain of 9.53 and pedestal of 0.88. To assess how parameter inaccuracies impact denoising performance, we perturbed either the gain or the pedestal (used to compute the Poisson–Gaussian loss) with ±10%. The resulting PSNRs after training using the Bayesian Poisson-Gaussian are reported in Table 5. All tested combinations scored within 0.08 of the parameters determined using the ground-truth data.

**Table 5.**
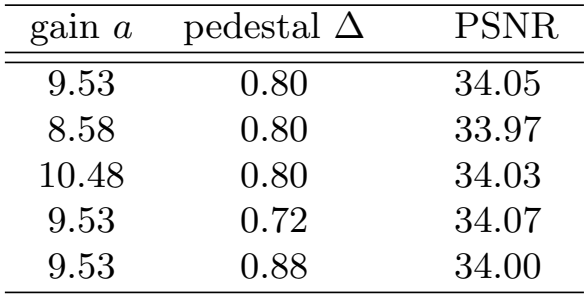
PSNR for different values of the gain and pedestal.

| gain *a* | pedestal Δ | PSNR |
|---|---|---|
| 9.53 | 0.80 | 34.05 |
| 8.58 | 0.80 | 33.97 |
| 10.48 | 0.80 | 34.03 |
| 9.53 | 0.72 | 34.07 |
| 9.53 | 0.88 | 34.00 |

#### 4.2.3 Denoising results on real experimental data

To test our newly proposed Bayesian loss function on real experimental fluorescence microscopy data, six publicly available datasets were used [5, 24]. As for these datasets the gain and pedestal were not known, these are first estimated using a blind-spot network before training with the Bayesian loss function from eq. (14). To test the effect of the blind-spot strategy, we included two networks: the N2S based masking scheme [20] using the DnCNN architecture [13], and the blind-spot strategy from N2K [21], which employs convolutional layers with a built-in blind spot. The latter approach is more effective during training as the gradients for all the pixels can be backpropagated instead of only for the masked pixels (as in a masking based approach). In terms of PSNR, our Poisson-Gaussian model achieved the best score among the self-supervised methods on 5 out of 6 datasets (Table 6). For the mouse skull nuclei dataset our method obtained a PSNR of 36.62 performing similar to the fully supervised U-Net [12, 41], which obtained 36.58. However, the approximation to the Poisson component with a Gaussian [6] managed to outperform the supervised U-Net by obtaining a PSNR of 36.97. The examples of noisy input data and the results of denoising are shown in Figures 7 and 8.

**Fig. 7.**
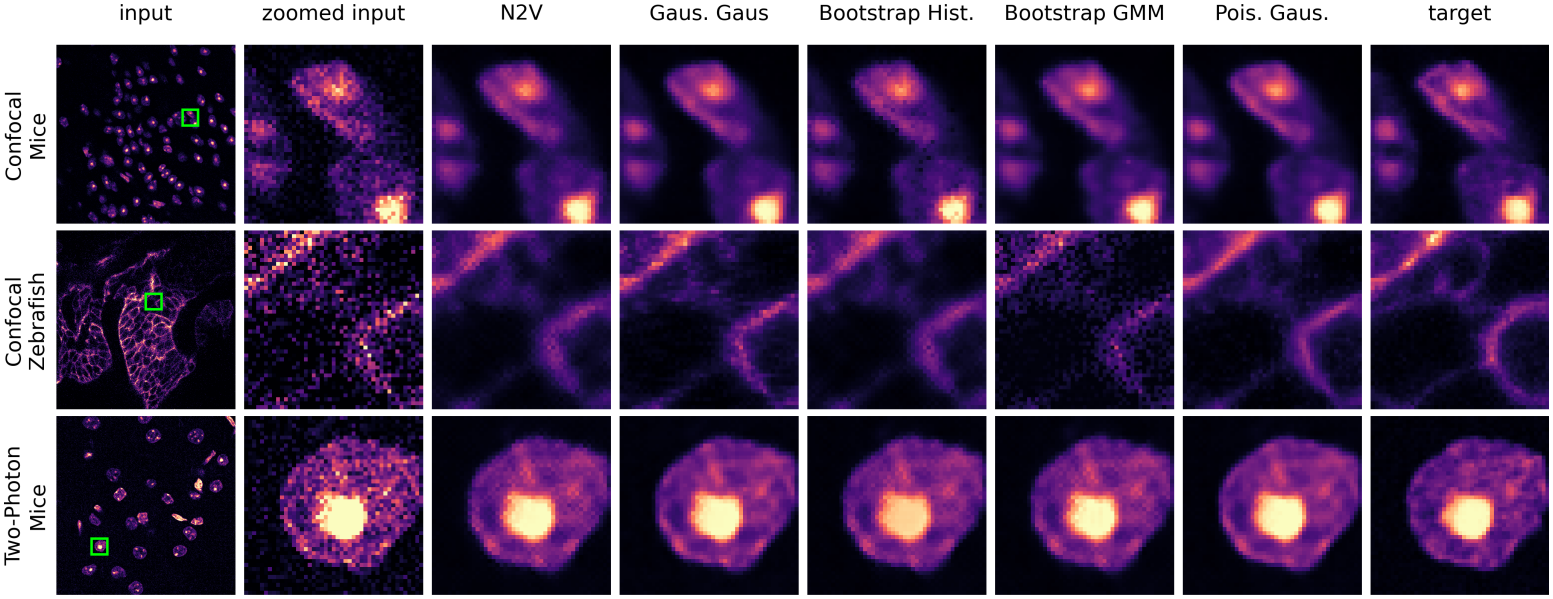
Noisy input and denoised output results on the 8-bit fluorescence microscopy data from Zhang et al. [5].

**Fig. 8.**
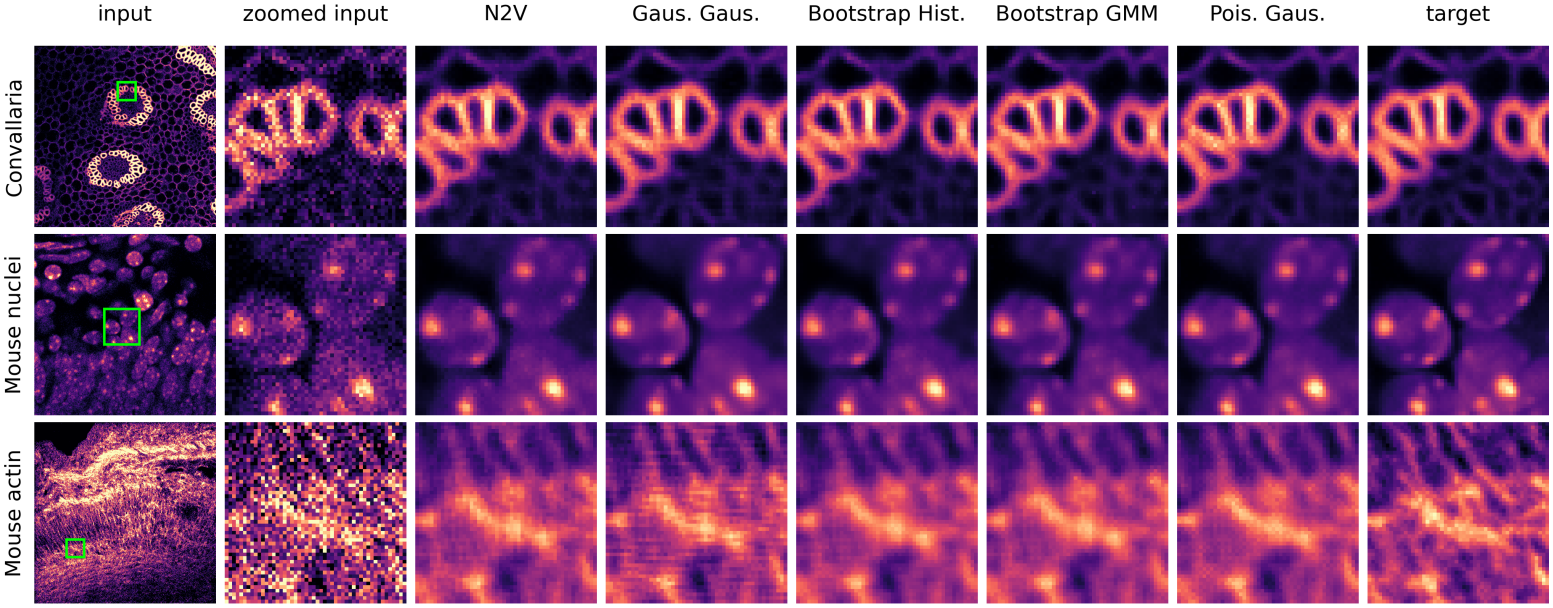
Noisy input and denoised output results on the 16-bit fluorescence microscopy data from Prakash et al. [24].

**Table 6.** PSNR scores for the real experimental fluorescence microscopy data [5, 24]. The methods are split into supervised and unsupervised by a horizontal line. Bold numbers indicate the best unsupervised method in terms of PSNR.

| Methods | Confocal Mice | Confocal Zebrafish | Two-Photon Mice | Conva-llaria | Mouse Nuclei | Mouse Actin |
|---|---|---|---|---|---|---|
| PN2V | 38.24 | 32.45 | 33.67 | 36.51 | 36.29 | 33.78 |
| U-Net | 38.38 | 32.93 | 34.35 | 36.71 | 36.58 | 34.20 |
| N2N | 38.19 | 32.93 | 34.33 | - | - | - |
| Gaus. Gaus. | 37.97 | 32.26 | 33.83 | 36.44 | **36.97** | 33.35 |
| N2V | 37.56 | 32.10 | 33.42 | 35.73 | 35.84 | 33.39 |
| Bootstrap GMM | 37.86 | 27.14 | 33.77 | 36.70 | 36.43 | 33.74 |
| Bootstrap Hist. | 36.98 | 32.23 | 33.53 | 36.19 | 36.31 | 33.61 |
| Pois. Gaus. N2S | 38.16 | 32.25 | 34.04 | 36.88 | 36.35 | **33.92** |
| Pois. Gaus. N2K | **38.43** | **32.34** | **34.11** | **37.03** | 36.62 | 33.87 |

The bootstrap GMM method [24] initially failed to converge on the Confocal Zebrafish data, a similar observation was made by the authors of Gaus. Gaus. [6]. After tuning the learning rate, we managed to get a network trained but did not succeed in obtaining a competitive PSNR score for this method.

Using the inference with eq. (16), we also determined the average and maximum photon counts for the Poisson-Gaussian datasets (Table 7). The observed photon counts for the Poisson-Gaussian datasets indicate that typical average photon counts observed in fluorescence microscope fall outside the range where a Poisson distribution can be accurately approximated by a Gaussian of equal mean and variance.

**Table 7.** Estimated maximum and average photon counts determined on the test data for the Poisson-Gaussian denoising datasets.

| Methods | Confocal Mice | Confocal Zebrafish | Two-Photon Mice | Conva-llaria | Mouse Nuclei | Mouse Actin |
|---|---|---|---|---|---|---|
| max. photon count | 51.2 | 12.3 | 31.2 | 76.8 | 106.7 | 34.9 |
| avg. photon count | 3.0 | 0.8 | 2.6 | 6.0 | 13.7 | 4.4 |

## 5 Discussion

The main focus of the presented work is on fluorescence microscopy, where corruption by the Poisson noise [3, 8, 9], or a Poisson-Gaussian mixture [5, 6, 10] is very common and unavoidable. Similar distributions, however, appear in many other imaging modalities. Medical imaging modalities as X-ray imaging and low-dose Computed Tomography (CT) are usually assumed to have Poisson-Gaussian noise [43– 46]. Positron Emission Tomography (PET) and Single-Photon Emission Computed Tomography (SPECT) images are assumed to be corrupted by Poisson noise [47–49]. Similarly to microscopy, astronomy imaging also suffers from the mixture of Poisson and Gaussian noise corruption [27, 50]. Even though the main results are reported using fluorescence microscopy, the proposed techniques are immediately applicable to any application (i.e. in medical imaging, astronomy, remote sensing, etc.) where dealing with Poisson or Poisson-Gaussian corrupted data is required. In our future work we plan to test the application of our Bayesian Poisson-Gaussian denoising framework across multiple imaging modalities beyond fluorescence microscopy. We further plan to assess the effect of our proposed denoising method on downstream tasks, in particular the detection of small spots imaged in the low-photon regime, where accurate modelling of the Poisson noise component becomes essential.

The photon counts in Table 7 show that typical fluorescence microscopy data fall outside the range where a Poisson distribution can be well-approximated by a Gaussian. This also explains why our exact model outperforms the Gaussian approximation (Gaus. Gaus.). Only the Mouse skull nuclei dataset had high enough photon counts, where the Gaussian approximation was justified and in this case the approximate method demonstrated the highest performance, see Table 6. However, obtaining such high photon counts usually demands either extremely bright fluorophores or extended exposure times during acquisition, which can be impractical in real-world experiments.

In this study, special attention was given to the accurate modeling of the image acquisition process, where additionally to the description of the noise sources, we also considered the constant shift/bias in the acquired photon counts due to the hardware/electronics of the imaging, termed as the pedestal. The previous literature combined *σ* and the pedestal Δ into a single parameter [6, 34] as their effect is difficult to decouple: increasing *σ* increases the observed variance, which at the same time can be reduced by changing the pedestal. Determining their values independently is difficult, as explained in Section 2.2.2. As underestimation of the pedestal can be compensated by overestimation of *σ*, the network can adapt for errors made in the estimation of Δ. This can explain why the network achieves similar PSNRs for different values of the pedestal (Table 5). Treating both Δ and *σ* as learnable parameters turned out to be unstable, resulted in reduced performance, most likely due to the intertwined effect on variance. It is important to note that the existing literature for Poisson-Gaussian denoising often does not consider the pedestal in the modeling, making it less applicable to variety of real-world applications in the fields of microscopy, medical imaging or astronomy [51–53].

For fluorescence microscopy data, the quantitative analysis using measured pixel intensities should be always interpreted with care [9, 54, 55], as the measured pixel values are related to, but not equal to, the number of photons [9]. The actual pixel values, for example, depend on the microscope settings. As a result, image acquisitions of the same biological sample with different settings are difficult to compare without careful calibration [56]. However, in our Bayesian denoising we do obtain actual photon counts during the inference (using eq. 16), which opens new possibilities for the quantification of intensity values in fluorescence microscopy. In other words, our method predicts photon counts directly, allowing easier comparison across datasets and simplifying quantitative analysis in fluorescence microscopy.

## 6 Conclusion

In this study we proposed a novel approach for image denoising, based on employing the artificial neural networks, utilizing the concept of a blind spot and unsupervised learning, in combination with Bayesian inference. We have derived two loss functions, which accurately model the considered noise models (Poisson, and the mixture of Poisson and Gaussian) required to train blind-spot networks and further used to perform the Bayesian inference, resulting in optimally denoised images. The performance of the proposed extensions and the sensitivity analysis were conducted and validated using synthetically simulated data, as well as real data from several biologically relevant studies. The method is especially useful for single molecule imaging, where low photon counts result in Poisson noise and blind-spot occlusion effects destroy the information about small objects. The treatment of the typical experimental data with proper and accurate modeling (avoiding commonly done approximation of the Poisson distribution with a Gaussian) resulted in state-of-the art performance for most of the considered cases (otherwise in indistinguishably similar performance).

## Declarations

### Ethics approval and consent to participate

Not applicable

### Consent for publication

Not applicable

### Availability of data and materials

This study made of use datasets publicly available data from [5, 23, 38], in addition to a simulated dataset. The code used for replicating this study will be made publicly available.

### Authors’ contributions

THW performed the conceptualization, methodological design of the work and wrote the required code to perform the experiments. Writing of the original draft and visualizations for the manuscript. JN reviewing & editing of the manuscript, funding acquisition and supervision. IS performed the conceptualization, supervision and & editing of the manuscript.

## Acknowledgements

Not applicable

